# Structural and biochemical characterization of the mammalian retrograde ER SNARE complex

**DOI:** 10.64898/2026.12.18.775164

**Authors:** Sévan Stroh, Dirk Fasshauer

**Affiliations:** Department of Computational Biology, Faculty of Biology and Medicine, University of Lausanne, CH-1015 Lausanne, Vaud, Switzerland

## Abstract

SNARE proteins mediate intracellular membrane fusion by assembling into highly conserved parallel four-helix bundles. Despite their central role in vesicular trafficking, the structural and biophysical properties of the retrograde endoplasmic reticulum (ER) SNARE complex remain poorly characterized. Here, we combine sequence analysis, biochemical reconstitution, circular dichroism spectroscopy and X-ray crystallography to characterize the mammalian complex formed by Syx18, Sec20/BNIP1, Use1 and Sec22. The recombinant SNARE motifs assemble into a stable, predominantly α-helical heterotetramer with an apparent melting temperature of approximately 76 °C. Its crystal structure, determined at 2.60 Å resolution, reveals the conserved parallel Qa–Qb–Qc–R architecture and characteristic layered core organization. Within this framework, the complex displays a non-canonical Q–S–D–R central layer, consistent with the enrichment of serine and aspartate at the corresponding positions in class-I SNARE sequences. A buried water molecule occupies an equivalent position in each of six crystallographically independent bundles, forming polar contacts with three helices. Substituting the central-layer residues with canonical glutamines does not systematically improve thermal stability, whereas comparative electrostatic calculations reveal a less negative mean surface potential than in representative SNARE complexes. Together, these findings establish the structural organization and biophysical properties of the retrograde ER SNARE complex, highlighting how distinct core interactions and surface electrostatics can be accommodated within the conserved SNARE architecture.

## Introduction

Vesicle trafficking is essential for the organization and maintenance of the eukaryotic endomembrane system, enabling the exchange of cargo between intracellular compartments. Transport vesicles shuttle proteins and lipids between the endoplasmic reticulum (ER), Golgi apparatus, endosomes, lysosomes and plasma membrane, ultimately delivering their cargo through fusion with specific target membranes. A central component of the membrane fusion machinery is the Soluble N-ethylmaleimide-sensitive factor Attachment protein REceptor (SNARE) family. Though exceptions exist, SNARE proteins are usually anchored in membranes through a C-terminal transmembrane helix and contain a 53-residue-long SNARE motif that is largely unstructured or conformationally dynamic before complex formation. When cognate SNAREs assemble, four SNARE motifs zipper into a highly stable parallel coiled coil. Assembly from the membrane-distal N-terminal end toward the membrane-proximal C-terminal end is thought to couple protein folding to the mechanical work required to bring two membranes into close apposition.^1–3^

The first high-resolution view of this architecture came from the neuronal SNARE complex. The crystal structure of syntaxin-1A, synaptobrevin-2 and the two SNARE motifs of the lipid-anchored SNAP-25 revealed a long, twisted, parallel four-helix bundle with a core organized into sixteen stacked layers of interacting side chains. Most of these layers are hydrophobic. At the center, however, the so-called 0-layer is polar and contains three glutamines and one arginine. The striking conservation of these residues across the SNARE superfamily led to the operational classification of SNARE motifs as Qa, Qb, Qc or R, and to the idea that a functional SNARE complex is built from one member of each class.^4–6^

Subsequent structural studies of late-endosomal, early-endosomal, yeast exocytic and autophagic SNARE complexes revealed the same parallel four-helix architecture.^7–10^ This organization reflects the classification of SNAREs into four basic types—Qa, Qb, Qc and R—each contributing a helix at a corresponding position within the complex.^11^

The SNARE proteins involved in retrograde transport to the endoplasmic reticulum (ER) are more divergent in sequence than many other members of their respective types (Fig. 1). In mammalian cells, this complex comprises Syntaxin 18 (Syx18; Qa), Sec20/BNIP1 (Qb), Use1 (Qc, also known as p31/D12) and Sec22 (R).^12–16^

**Figure 1.**
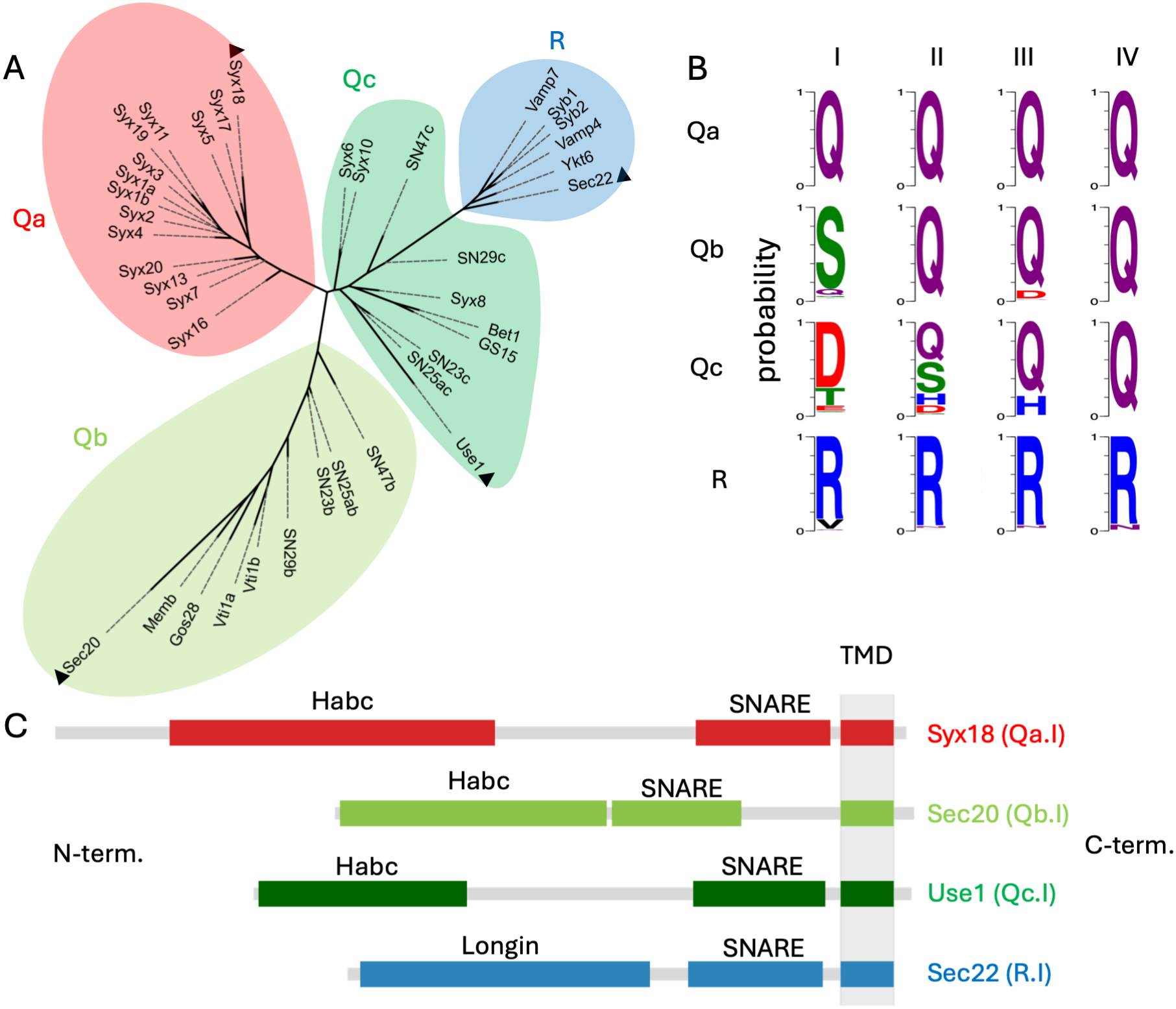
Classification of human SNARE proteins and conservation of the ionic 0-layer. **(A)** Phylogenetic tree of SNARE-motif sequences from 39 human SNARE proteins, grouped by complex position into Qa-, Qb-, Qc- and R-SNAREs (red, light green, dark green and blue, respectively). Black triangles mark Syx18, Sec20/BNIP1, Use1 and Sec22, the components of the retrograde ER SNARE complex. **(B)** Sequence logos of the ionic 0-layer for Qa, Qb, Qc and R-SNAREs, grouped by class I–IV (ER, Golgi, endosomal and secretory/neuronal, respectively). Class I SNAREs are enriched in serine at Qb and aspartate at Qc, yielding a non-canonical Q–S–D–R signature in the retrograde ER complex. Logos were generated from 631–2’540 representative sequences for each position/class combination and are colored by chemical properties. **(C)** Domain organization of the mouse class I SNAREs in the retrograde ER complex, drawn to scale from full-length protein sequences. Syx18 (Qa.I), Sec20/BNIP1 (Qb.I) and Use1 (Qc.I) contain N-terminal Habc domains, whereas Sec22 (R.I) contains an N-terminal Longin domain. The corresponding 0-layer residues are Syx18 Q276, Sec20 S166, Use1 D208 and Sec22 R159. In all four proteins, the SNARE motif is followed by a C-terminal transmembrane helix; the gray box denotes the phospholipid bilayer.

Their central 0-layer contains glutamine, serine, aspartate and arginine (Q–S–D–R), respectively, rather than the canonical Q–Q–Q–R composition. Here, we characterize the assembly, structure and thermal stability of this complex using recombinant SNARE motifs.

## Materials and Methods

### SNARE sequence collection, phylogenetic analysis and sequence-logo generation

SNARE sequences and annotations were obtained from the publicly accessible Tracey database (https://tracey.unil.ch), a curated resource for SNARE protein classification.^11,17,18^ The 53-amino acid-long SNARE motifs of 39 human SNARE proteins were extracted and aligned for phylogenetic analysis using the MAFFT^19^ alignment algorithm. A maximum-likelihood phylogeny was inferred using IQ-TREE 3.^20^ Model selection was performed automatically using ModelFinder (-m MFP)^21^, and branch support was assessed using 1,000 ultrafast bootstrap^22^ replicates and 1,000 SH-like approximate likelihood-ratio test (SH-aLRT)^23^ replicates.

To assess conservation of the central ionic 0-layer across SNARE classes, all available sequences in the Tracey database classified according to both SNARE position (Qa, Qb, Qc and R) and functional class (I–IV) were retrieved. Sequences were grouped by SNARE position and class, and the residues aligned at the 0-layer position were extracted. Sequence logos were generated using the WebLogo 3^24^ web interface, with residue frequencies displayed as probabilities.

### Recombinant protein expression and purification

Recombinant constructs of murine Syx18 (240–312), Sec20 (133–198), Use1 (174–239) and Sec22 (128–195) were synthesized and cloned into pET-28a(+) expression vectors by GenScript, yielding proteins fused to an N-terminal hexahistidine (His_6_) tag followed by a thrombin cleavage site. The Sec20 S166Q and Use1 D208Q substitutions were introduced to generate the corresponding single mutants and the Sec20 S166Q/Use1 D208Q double-mutant complex.

Proteins were expressed individually in chemically competent *Escherichia coli* BL21(DE3) cells (Novagen, Cat. No. 70235). Overnight precultures were used to inoculate LB medium (1:100 v/v) supplemented with 50 μg/mL kanamycin. Cultures were grown at 37 °C to an OD_600_ of 0.6 ± 0.2, and protein expression was induced with 1 mM isopropyl β-D-1-thiogalactopyranoside. Cells were further incubated for 4 h at 37 °C and harvested by centrifugation at 2’200 × *g* for 30 min at 4 °C.

Cell pellets were resuspended in affinity-chromatography buffer containing 20 mM Tris-HCl, pH 8.0, 500 mM NaCl and 8 mM imidazole, supplemented with 0.5% (v/v) Triton X-100, 1 mM phenylmethylsulfonyl fluoride, 0.25 mg/mL lysozyme, 10 mM MgCl_2_, 10 µg/mL DNase I and 6 M urea. Cells were lysed by sonication using a Branson Sonifier, and lysates were clarified by centrifugation at 25’000 × *g* for 1 h at 4 °C.

Clarified lysates were applied to Ni^2+^-charged ROTI® Garose resin (Carl Roth, Germany, Cat. No. 1308.2). The resin was washed with affinity buffer and bound proteins were eluted with buffer containing 500 mM imidazole. Urea was not maintained during the subsequent purification steps.

Eluted proteins were dialyzed against 20 mM Tris-HCl, pH 7.4, 150 mM NaCl, 1 mM DTT and 1 mM EDTA, in the presence of bovine thrombin (Merck, Cat. No. 605157) to remove the His_6_ tag. Thrombin was added at 0.5 U per mg of protein. Following dialysis, Syx18 was purified by anion-exchange chromatography on a HiRes Q column, whereas Sec20, Use1 and Sec22 were purified by cation-exchange chromatography on a HiRes S column (Cytiva). Proteins were loaded in 20 mM Tris-HCl, pH 7.4, 150 mM NaCl, 1 mM DTT and 1 mM EDTA and eluted using a linear NaCl gradient from 150 mM to 1 M.

For preparative purification of the wild-type and mutant retrograde ER SNARE complex, affinity-purified Syx18, Sec20, Use1 and Sec22 were mixed at an equimolar ratio and dialyzed overnight at 4 °C in the presence of bovine thrombin to remove the N-terminal His_6_ tags. Following dialysis, the complex was purified by sequential ion-exchange chromatography using HiRes Q and HiRes S columns.

Protein purity was routinely assessed by SDS-PAGE, and the identities of all recombinant proteins were confirmed by mass spectrometry at the Protein Analysis Facility (PAF), Center for Integrative Genomics, University of Lausanne. Protein concentrations were determined either from measuring absorbance at 280 nm or using the Bradford assay, depending on the spectroscopic properties of the individual SNARE fragments. Syx18 and Use1 concentrations were primarily determined by Bradford assay, whereas Sec20 and Sec22 were quantified spectrophotometrically. Concentrations of assembled SNARE complexes were determined by absorbance at 280 nm.

### Complex assembly, native PAGE and analytical size-exclusion chromatography

Purified Syx18, Sec20, Use1 and Sec22 were mixed at equimolar ratios and incubated overnight at 4 °C to allow complex formation. Individual proteins, the indicated binary and ternary combinations, and the four-component mixture were analyzed by native polyacrylamide gel electrophoresis (native PAGE) using 8% polyacrylamide gels and a Tris–glycine buffer system.

Individual SNARE proteins and the assembled quaternary complex were analyzed by analytical size-exclusion chromatography on a Superdex 200 10/300 GL column (Cytiva) equilibrated in 20 mM Tris-HCl, pH 7.4, and 150 mM NaCl. Protein elution was monitored by absorbance at 230 nm and plotted as a function of elution volume. Apparent molecular masses were estimated from a calibration curve generated using molecular-mass standards.

### Circular-dichroism spectroscopy

Far-UV circular dichroism (CD) spectra of the wild-type, Sec20 S166Q, Use1 D208Q and Sec20 S166Q/Use1 D208Q double-mutant complexes were recorded at 10 µM using a Chirascan V100 spectrometer (Applied Photophysics) in 20 mM sodium phosphate, pH 7.4, and 150 mM NaCl. Measurements were performed in 0.1-cm pathlength quartz cuvettes, and spectra were collected from 190 to 260 nm at 23 °C.

Thermal unfolding was monitored at 220 nm while heating samples from 10 to 90 °C at 0.5 °C/min. Ellipticity values were normalized to fraction unfolded, with the initial signal defined as 0 and the signal at 90 °C as 1. Apparent melting temperatures (T_m_) were defined as the temperature at which the fraction unfolded reached 0.5.

### Crystallization, data collection and structure determination

The purified retrograde ER SNARE complex was concentrated to approximately 12.1 mg/mL and submitted for crystallization screening at the Protein Technologies, Production and Structure Platform (PTPSP), EPFL. Crystallization plates were incubated at 18 °C. Crystals were obtained using the hanging drop method in BCS condition D9 containing 5% (v/v) T-mate, pH 7.0, 0.1 M sodium cacodylate, pH 5.3, 15% (v/v) PEG Smear Broad and 10% (v/v) ethylene glycol. Crystals were harvested, cryocooled in liquid nitrogen and used for X-ray diffraction experiments at the European Synchrotron Radiation Facility (ESRF), Grenoble, France. Diffraction data were processed using autoPROC (version 20250717)^25^, with indexing and integration performed using XDS^26^. Crystal symmetry was assessed using POINTLESS^27^, and the data were scaled using AIMLESS^28^. Diffraction anisotropy was analyzed and corrected using STARANISO (version 3.0.12). The structure was solved by molecular replacement using Phaser as implemented in PHENIX^29^, with an AlphaFold Server-predicted model of the mouse retrograde ER SNARE complex as the search model^30^. Subsequent structure refinement was performed using PHENIX 1.21.2_5419^31^, with iterative manual model building in Coot 0.9.8.96^32^. The final atomic model and associated structure factors were deposited in the Worldwide Protein Data Bank (wwPDB) under accession code 30JL.

Residue numbering in the text and figures follows the full-length murine protein sequences. By contrast, the crystallographic model was numbered according to the recombinant fragments used for structure determination, beginning at the first residue of each construct. Residue numbers were therefore converted to the corresponding full-length positions when discussing the structure.

### Structural analyses

Structural comparisons were performed against representative SNARE complexes with PDB entries 1SFC, 1GL2, 2NPS, 3B5N and 4WY4. Structures were superimposed using Cα atoms of the four SNARE helices, and root mean square deviation (R.m.s.d.) values were calculated following structural alignment. Electrostatic surface potentials were calculated in UCSF ChimeraX ver1.12^33^ using the coulombic command with Amber20 charges assigned to standard residues. All structures were analyzed using identical electrostatic settings to allow qualitative comparison of surface charge distributions. Hydrogen-bonding interactions within the 0-layer were identified in UCSF ChimeraX using the default settings from the hydrogen-bond detection tool and visualized as dashed lines.

## Results

### Syx18, Sec20, Use1 and Sec22 assemble into a stable α-helical heterotetramer

We expressed and purified the SNARE motif regions of mouse Syx18, Sec20/BNIP1, Use1 and Sec22, the four components of the retrograde ER SNARE complex (Fig. 1). These proteins belong to the Qa, Qb, Qc and R types, respectively, and their greater sequence divergence is illustrated by their long branches in the human SNARE tree (Fig. 1A). Figure 1 also summarizes their 0-layer composition and domain organization (Fig. 1B–C). Because the individual proteins showed limited solubility, we extracted them under denaturing conditions and purified them by immobilized-metal affinity chromatography. After removal of the denaturant, we further purified the individual proteins by ion-exchange chromatography and mixed the four components to assemble the core SNARE complex.

We used native PAGE to assess complex formation qualitatively (Fig. 2A). Among the individual proteins, only Syx18 migrated efficiently into the gel. When we combined Syx18, Sec20 and Sec22, we observed an additional, slower-migrating band above the Syx18 signal, consistent with formation of a ternary complex. Adding Use1 produced a distinct, slower-migrating species near the top of the gel, consistent with assembly of the four-component retrograde ER SNARE complex.

**Figure 2.**
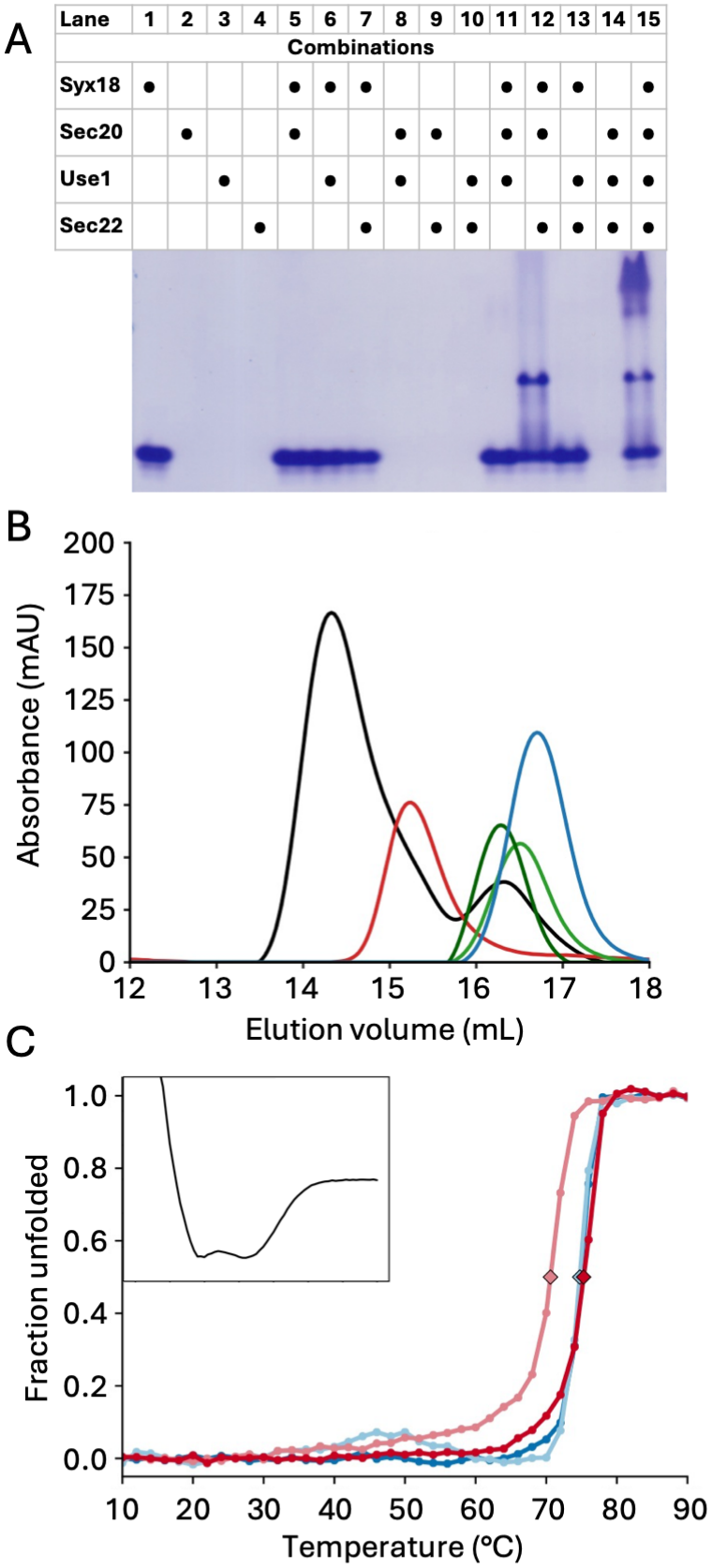
Assembly and thermal stability of the retrograde ER SNARE complex. **(A)** Native PAGE analysis of retrograde ER SNARE assembly. Lane composition is indicated above the gel. Among the individual proteins, only Syx18 migrates into the gel under these conditions. Combining Syx18, Sec20 and Sec22 produces an additional, slower-migrating band consistent with the formation of a ternary complex. Adding Use1 results in a distinct species with further reduced mobility, consistent with assembly of the four-component retrograde ER SNARE complex. **(B)** Size-exclusion chromatography profiles of Syx18, Sec20, Use1 and Sec22 (red, light green, dark green and blue, respectively) and of the assembled complex (black). The assembled complex elutes at lower volume than the individual proteins, consistent with formation of a higher-order assembly. **(C)** Thermal unfolding monitored by circular dichroism at 220 nm for the wild-type complex (WT, dark blue), Sec20 S166Q (light blue), Use1 D208Q (pink), and the Sec20 S166Q/Use1 D208Q double mutant (dM, red). The inset shows the far-UV CD spectrum of the WT complex.

We assessed complex assembly by size-exclusion chromatography (SEC; Fig. 2B). The reconstituted complex eluted earlier than the individual SNARE components and formed a well-defined peak. We estimated its apparent molecular mass at approximately 33 kDa, consistent with a heterotetramer comprising the four SNARE motifs.

We then analyzed the wild-type complex by far-UV circular dichroism (CD). Its spectrum showed minima at 208 and 220 nm, consistent with a predominantly α-helical structure (Fig. 2C, inset). To assess thermal stability, we monitored the CD signal at 220 nm as we heated the complex. The wild-type complex underwent a cooperative unfolding transition, with an apparent melting temperature of approximately 76 °C (Fig. 2C). Together, these results support the assembly of a stable, predominantly α-helical retrograde ER SNARE complex in solution.

### The ER SNARE complex forms a parallel four-helix bundle

We crystallized the purified retrograde ER SNARE complex and determined its structure by X-ray crystallography at 2.60 Å resolution (Table 1). We observed six crystallographically independent four-helix SNARE bundles in the asymmetric unit. Table 1 summarizes the data-collection, refinement and model-validation statistics.

**Table 1.** Data collection and refinement statistics.

|  | **Retrograde ER SNARE complex (30JL)** |
|---|---|
| **Data collection** |  |
| Wavelength (Å) | 0.9655 |
| Resolution range (Å) | 98.48–2.60 (2.67–2.60) |
| Space group | P1 2<sub>1</sub> 1 |
| Unit-cell parameters | a = 90.34 b = 95.75 c = 102.14<br>α = γ = 90 β = 105.39 |
| Unique reflections | 37227 (636) |
| Multiplicity | 4.5 |
| Completeness (%) | 71.87 (16.04) |
| Mean *I*/*σ*(*I*) | 5.5 |
| R<sub>merge</sub> | 0.183 |
| CC<sub>1/2</sub> | 0.991 |
| Anisotropy | 0.124 |
| **Refinement** |  |
| Reflections used for refinement | 37227 (636) |
| Reflections used for R<sub>free</sub> | 1890 (40) |
| R<sub>work</sub> | 0.2134 |
| R<sub>free</sub> | 0.2760 |
| **Model** |  |
| Protein atoms | 11,734 |
| Water molecules | 60 |
| Protein residues | 1,481 |
| **Average B-factors (Å<sup>2</sup>)** |  |
| Protein | 41.25 |
| Water | 29.29 |
| **Geometry** |  |
| R.m.s.d. bond lengths (Å) | 0.006 |
| R.m.s.d. bond angles (°) | 0.94 |
| **Validation** |  |
| Ramachandran favored (%) | 99.86 |
| Ramachandran outliers (%) | 0.00 |
| Rotamer outliers (%) | 1.51 |
| Clashscore | 8.19 |

The crystal structure reveals a parallel four-helix bundle, with Syx18, Sec20, Use1 and Sec22 occupying the Qa, Qb, Qc and R positions, respectively. This arrangement is shared with the previously characterized SNARE complexes. The bundle displays the characteristic stacked core layers, with predominantly hydrophobic packing across the representative layers shown in Fig. 3A. The ER SNARE complex closely resembles the neuronal, early- and late-endosomal, yeast exocytic and autophagic SNARE complexes, with backbone R.m.s.d of 1.04–1.46 Å (Supplementary Fig. S1).

**Figure 3.**
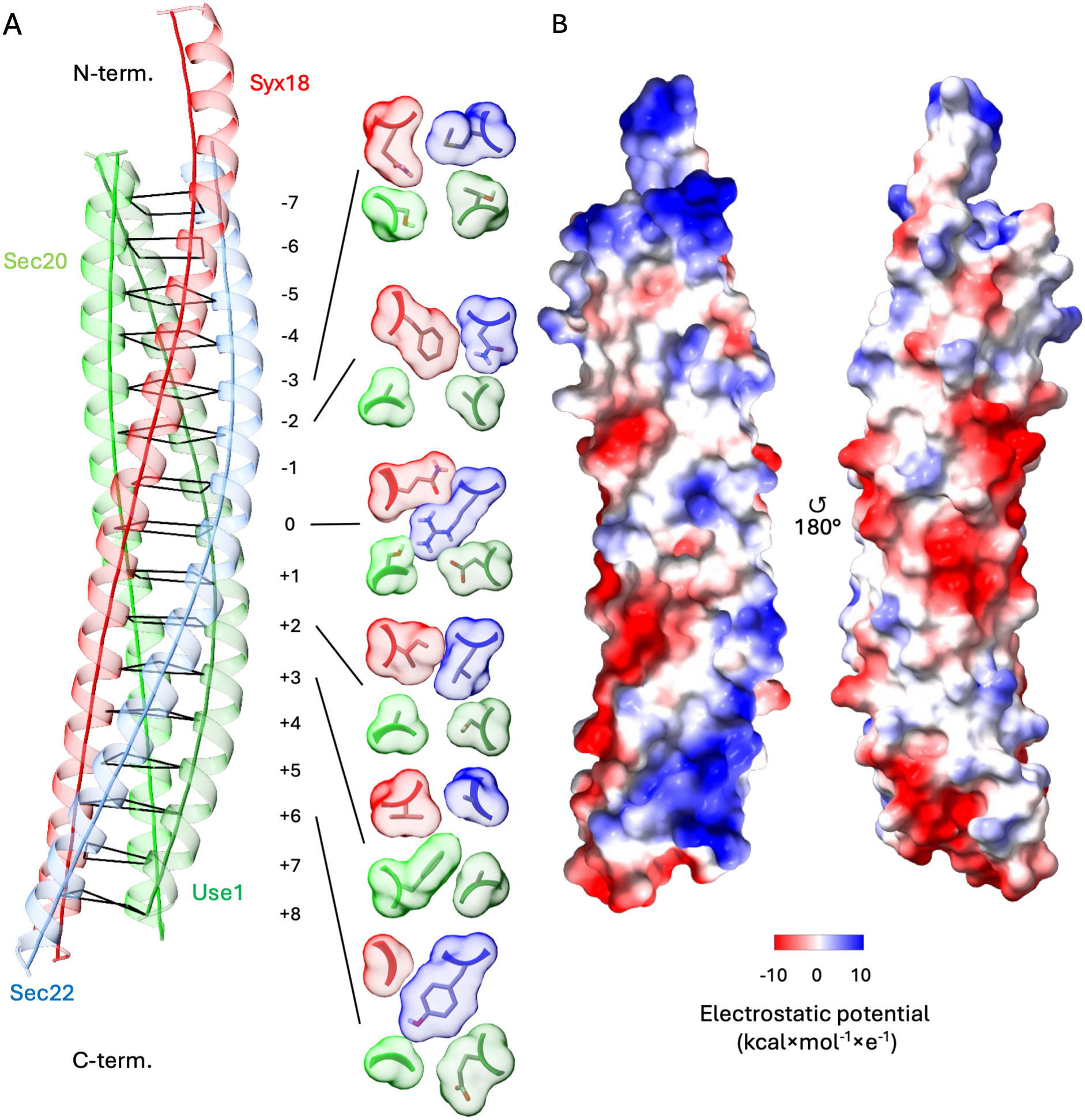
Crystal structure and electrostatic surface of the retrograde ER SNARE complex. **(A)** Cartoon representation of the parallel four-helix bundle formed by Syx18, Sec20, Use1 and Sec22 (red, light green, dark green and blue, respectively). Black lines connect residues that contribute to successive core layers from −7 to +8. Cross-sections on the right show representative layers, including the central 0-layer. **(B)** Electrostatic surface of the complex in two orientations rotated 180° relative to each other around the complex axis. Red and blue indicate negative and positive electrostatic potentials, respectively. Supplementary Fig. S2 shows the electrostatic surfaces of the comparison SNARE complexes, and Supplementary Table S2 reports their calculated potentials.

We next compared the calculated surface potentials of the ER complex and the representative SNARE complexes (Fig. 3B; Supplementary Fig. S2). The ER complex showed a less negative mean surface potential, while retaining positive and negative potentials within ranges comparable to those of the other complexes (Supplementary Table 2). Thus, the calculations indicate a difference in the overall surface-potential distribution, rather than an absence of strongly charged regions.

### A hydrated polar network accommodates the Q–S–D–R 0-layer

We observed well-defined electron density throughout the SNARE motifs in all six crystallographically independent bundles, with weaker density largely confined to the flanking helical termini. The side chains of Syx18 Q276, Sec20 S166, Use1 D208 and Sec22 R159 were well resolved, revealing a compact Q–S–D–R central layer (Fig. 4).

**Figure 4.**
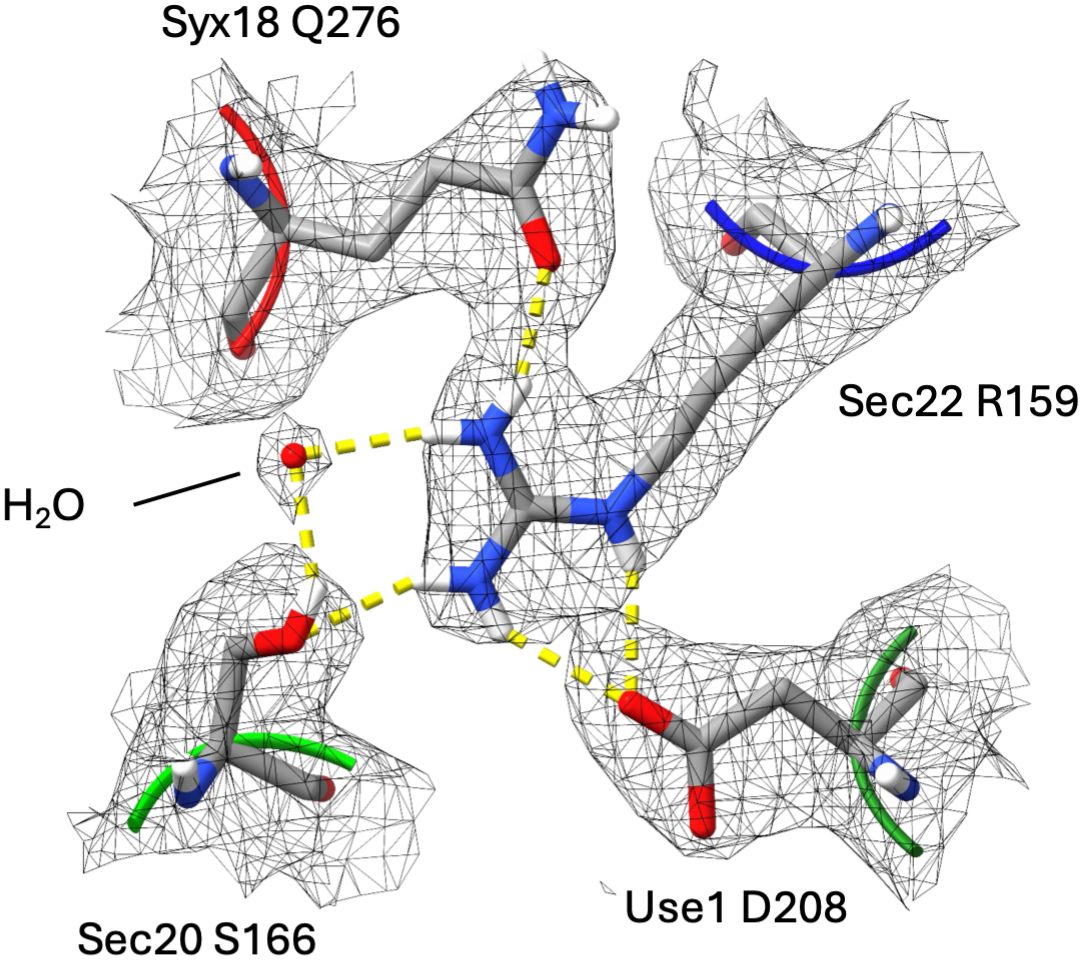
Electron density and polar network at the non-canonical Q–S–D–R 0-layer. Close-up view of the central layer comprising Syx18 Q276, Sec20 S166, Use1 D208 and Sec22 R159. Gray mesh represents the 2mFo−DFc electron density map contoured at 1.0σ; yellow dashed lines indicate hydrogen-bonding interactions. Each of the six crystallographically independent bundles contains a modeled water molecule at an equivalent site. Across these copies, mean distances from the water oxygen to the Syx18 V273 backbone carbonyl oxygen, Sec20 S166 hydroxyl oxygen and Sec22 R159 guanidinium nitrogen are 2.62 ± 0.10, 2.89 ± 0.14 and 2.83 ± 0.19 Å, respectively. Water oxygen B factors range from 19.9 to 29.8 Å^2^ (mean 25.3 ± 4.3 Å^2^), compared with mean B factors of 26.2 Å^2^ for surrounding protein atoms within 4 Å and 29.3 Å^2^ for all modeled waters. Distances and water oxygen B factors are reported as mean ± SD across the six crystallographically independent bundles (n = 6).

We modeled one buried water molecule at an equivalent site in each of the six crystallographically independent bundles. The water oxygen lies within hydrogen-bonding distance of the Syx18 V273 backbone carbonyl oxygen, the Sec20 S166 hydroxyl oxygen and a Sec22 R159 guanidinium nitrogen, connecting polar groups from three helices. The recurrence of this arrangement across all six bundles, together with water B factors comparable to those of nearby protein atoms, supports an ordered hydration site within the bundle core.

Compared with the canonical Q–Q–Q–R layer, the ER complex contains a shorter serine side chain at the Qb position and an aspartate carboxylate at the Qc position. The latter is expected to carry a negative charge near neutral pH. The structure accommodates these chemical differences within a compact central polar network.

### Reverting the Q–S–D–R 0-layer to the canonical Q–Q–Q–R configuration preserves thermal stability

To assess how the non-canonical 0-layer composition contributes to the thermal stability of the ER SNARE complex, we introduced the Sec20 S166Q and Use1 D208Q substitutions individually and together. These substitutions replace the Qb serine and Qc aspartate with glutamine, yielding a canonical Q–Q–Q–R layer in the double mutant.

We purified complexes containing each single substitution or both substitutions and analyzed them by far-UV CD spectroscopy. All variants exhibited spectra characteristic of predominantly α-helical assemblies. We then monitored thermal unfolding by CD and found that the Use1 D208Q substitution lowered the apparent melting temperature relative to wild type, whereas Sec20 S166Q and the double mutant showed melting behavior comparable to wild type (Fig. 2C).

## Discussion

The retrograde ER SNARE complex forms a stable, parallel four-helix bundle, with Syx18, Sec20, Use1 and Sec22 occupying the Qa, Qb, Qc and R positions, respectively. Its overall structure closely resembles previously characterized SNARE complexes, while differences in core packing involve several layers, including the central Q–S–D–R layer and its associated buried water molecule. Thus, despite their greater sequence divergence, the ER SNAREs retain the characteristic architecture through which SNARE assembly between opposing membranes can drive fusion. This conservation can be understood in the context of SNARE evolution. Phylogenetic analyses support a common ancestry of SNARE proteins, and our characterization of a prototypical Heimdallarchaeal SNARE demonstrates that a single SNARE type can form a homotetrameric four-helix bundle.^34^ Subsequent duplication and divergence likely established the four eukaryotic SNARE types, followed by further expansion before the last eukaryotic common ancestor (LECA) into approximately four basic sets associated with different trafficking pathways. The retrograde ER complex represents the most sequence-divergent of these sets, yet retains the same basic assembly principle, illustrating how the four-helix architecture has persisted throughout SNARE diversification.

In cells, assembly of the ER SNARE complex is coordinated with the capture of incoming transport vesicles. Structural studies in yeast show that the N-terminal domains of Sec20 and Use1 form integral parts of the Dsl1 tethering machinery, linking the organization of the ER SNAREs to vesicle tethering.^35,36^ Biochemical associations between the mammalian NRZ complex and the syntaxin-18 machinery support a similar organization in mammals^37^. These observations place the four-helix bundle characterized here within a larger assembly that coordinates vesicle recognition and SNARE complex formation during Golgi-to-ER transport. How these interactions guide assembly of the membrane-bridging complex remains an important question.

At the molecular level, the purified ER SNARE complex undergoes cooperative thermal unfolding at approximately 75 °C, demonstrating substantial stability despite its divergent core composition. This apparent melting temperature is lower than those reported for neuronal and early-endosomal complexes and slightly below that of the late-endosomal complex. Nevertheless, considerable variation in thermal stability occurs among functional SNARE complexes: the yeast exocytic complex unfolds at approximately 55 °C, depending on construct boundaries.^9^ The stability of the ER complex is therefore compatible with its role in membrane fusion, although thermal unfolding of the isolated core does not directly measure its capacity to drive this process. Replacing the central-layer serine and aspartate with glutamines did not consistently increase stability. Whereas the Sec20 S166Q substitution and the double substitution produced melting behavior comparable to wild type, Use1 D208Q lowered the apparent melting temperature. The recovery of wild-type-like stability in the double mutant suggests that the effects of the two residues are interdependent, rather than determined simply by conformity to the canonical Q–Q–Q–R composition.

Our findings show that substantial sequence divergence, including substitutions in the central polar layer, is compatible with the conserved architecture and high stability of the SNARE bundle. The ER complex thus extends the structural evidence for a common assembly principle across functionally specialized SNAREs. Reconstitution with membrane-anchored proteins and their associated tethering and regulatory factors will help establish how its distinctive core interactions contribute to assembly, membrane fusion and subsequent recycling.

## Acknowledgments

We thank the Protein Technologies, Production and Structure Platform (PTPSP, EPFL) for crystallization screening, the staff at the European Synchrotron Radiation Facility (ESRF) for assistance with X-ray diffraction data collection, and the Protein Analysis Facility (PAF, University of Lausanne) for mass spectrometry analyses.

## Author Contributions

S.S. performed the biochemical experiments, sequence analyses, structure determination, and biophysical characterization, and prepared the figures. D.F. conceived the project, secured funding, and supervised the research. Both authors wrote and revised the manuscript.

## Data Availability

The atomic coordinates and structure factors of the mammalian retrograde ER SNARE complex have been deposited in the Protein Data Bank under accession code 30JL. Data supporting the findings of this study are presented in the article and its Supplementary Information.

## Supplementary Information

Supplementary Information is provided as a separate file accompanying this manuscript.

