## Supplementary Information for "Structural and biochemical characterization of the mammalian retrograde ER SNARE complex"


### Supplementary Material

| SNARE position | Class I<br>(ER trafficking) | Class II<br>(Golgi trafficking) | Class III<br>(Endosomal Trafficking) | Class IV<br>(Secretory Trafficking) |
| --- | --- | --- | --- | --- |
| **Qa** | 683 | 749 | 2223 | 2540 |
| **Qb** | 631 | 1265 | 1315 | 1210 |
| **Qc** | 655 | 950 | 1882 | 1193 |
| **R** | 973 | 1025 | 1370 | 1019 |

***Supplementary Table S1: Number of SNARE sequences retrieved from Tracey for sequence-logo generation.***

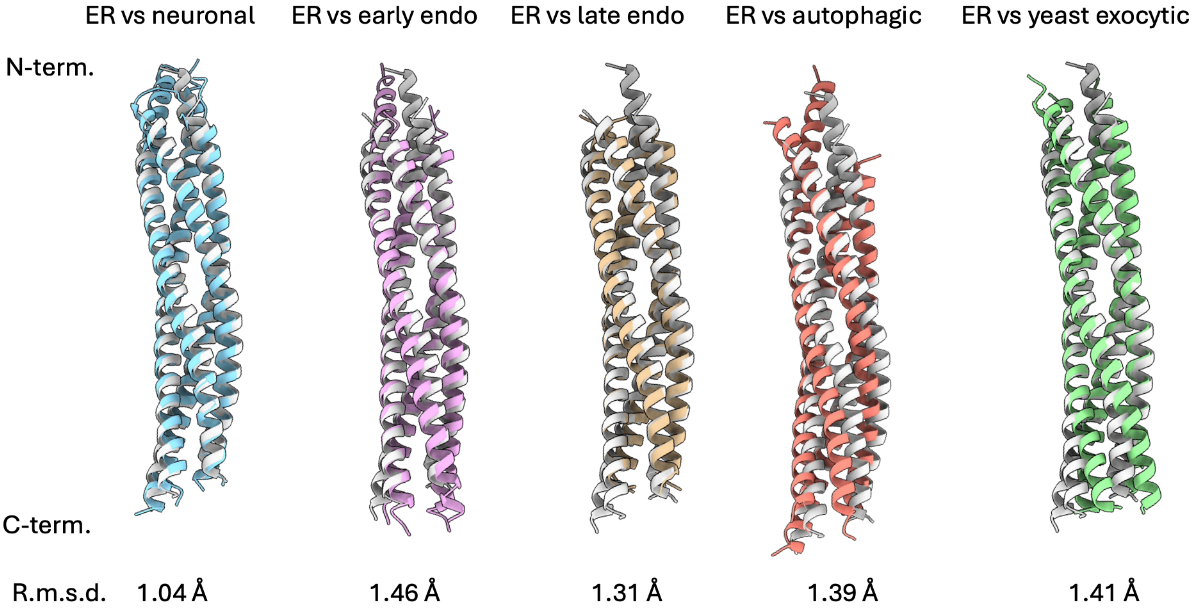


***Supplementary Figure S1. Structural comparison of the retrograde ER SNARE complex with canonical SNARE complexes.*** *Superposition of the retrograde ER SNARE complex (30JL, grey) with the neuronal (1SFC, cyan), early endosomal (2NPS, magenta), late endosomal (1GL2, beige), autophagic (4WY4, terracotta), and yeast exocytic/plasma membrane (3B5N, lime) SNARE complexes. Structures were aligned using the Cα atoms of the four-helix complexes. Root-mean-square deviation (R.m.s.d.) values following structural alignment are indicated below each superposition.*

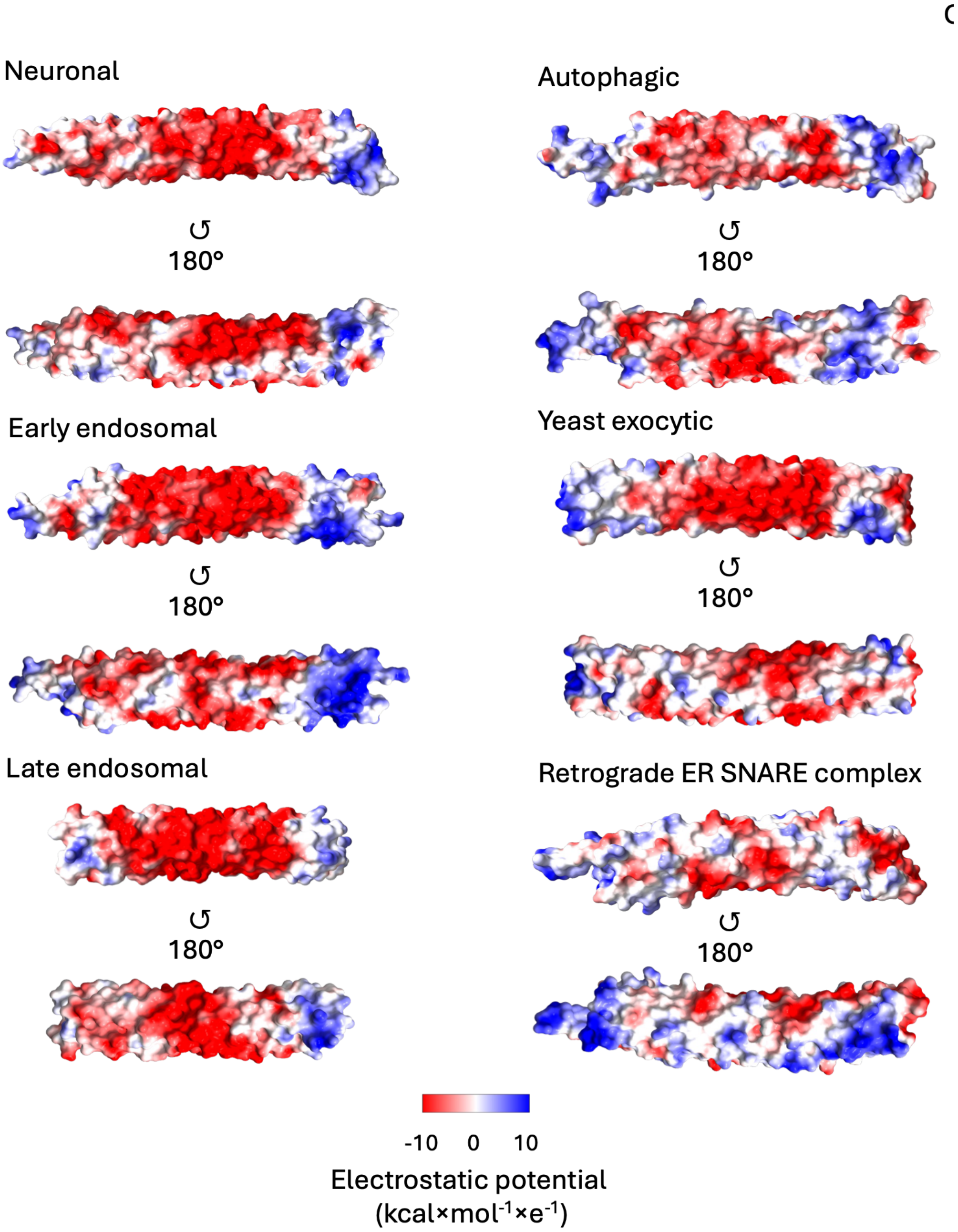


***Supplementary Figure S2. Electrostatic surface comparison of representative SNARE complexes.*** *Solvent-excluded surface representations of the neuronal (1SFC), early endosomal (2NPS), late endosomal (1GL2), autophagic (4WY4), yeast exocytic/plasma membrane (3B5N), and retrograde ER (30JL) SNARE complexes are shown in a common orientation, with the C-terminal end on the left and the N-terminal end on the right, and after 180° rotation about the complex axis. Electrostatic potentials were calculated in ChimeraX using the coulombic command with Amber20 default charges. Negative and positive potentials are shown in red and blue, respectively, on the indicated scale.*

| Complex | PDB | Min | Mean | Max |
| --- | --- | --- | --- | --- |
| Neuronal | 1SFC | -22.07 | -4.36 | 14.58 |
| Late endosomal | 1GL2 | -24.37 | -5.37 | 13.08 |
| Early endosomal | 2NPS | -23.06 | -2.95 | 15.54 |
| Autophagic | 4WY4 | -19.29 | -2.14 | 14.56 |
| Yeast exocytic | 3B5N | -20.11 | -3.50 | 14.96 |
| Retrograde ER | 30JL | -21.42 | -0.73 | 17.24 |

***Supplementary Table S2. Summary of Coulombic surface potentials of representative SNARE complexes.*** *Minimum, mean and maximum Coulombic surface potential values were calculated in ChimeraX on the solvent-excluded surface of the intact four-helix complex using Amber20 default charges for standard residues. Electrostatic potentials are expressed in kcal* $\times\ mol^{-1} \times e^{-1}$*. Values should be interpreted qualitatively.*
